# Roles of Hydration in GroEL Allosteric Transitions: A Single-Molecule FRET and Native Mass Spectrometry Study

**DOI:** 10.64898/2026.12.15.774314

**Authors:** Morgan Powers, Kacie A. Evans, Hays S. Rye, David H. Russell

**Affiliations:** Department of Biochemistry and Biophysics, Texas A&M University, College Station, Texas 77843; Department of Chemistry, Texas A&M University, College Station, Texas 77843

## Abstract

Hydration is a critical component of protein function, influencing protein-ligand interactions, enzymatic activity, and conformational dynamics. Molecular simulations and native mass spectrometry (nMS) have provided insights into how hydration contributes to protein-ligand interactions and the temperature-dependent organization of protein hydration networks. Yet, comparatively little is known about how hydration influences the coupling between ligand binding and allosteric motion. Here, the GroEL single-ring variant (SR1), a classic allosteric model, was used to investigate the influence of hydration on ATP-driven conformational transitions. ATP promotes the allosteric transition associated with the GroEL functional cycle, allowing hydration-dependent binding to be connected with a biologically relevant allosteric response. Native MS was combined with single-molecule Förster resonance energy transfer (smFRET) to relate the thermodynamics of successive ATP-binding events to the conformational states and exchange dynamics underlying allosteric transitions. ATP binding and conformational dynamics were examined in ethylenediamine diacetate (EDDA) prepared in H_2_O and D_2_O. Substitution of H_2_O with D_2_O results in altered ATP-binding thermodynamics and increased conformational exchange among SR1 microstates. Together, these results demonstrate that the hydration environment modulates the coupling between ATP binding and conformational dynamics, supporting an active role for water in the microstate transitions that underpin large-scale GroEL allostery.

## Introduction

Hydration of biomolecules such as proteins is essential because water mediates not only protein stability and structure, but protein-protein interactions, protein-ligand interactions, enzymatic reactions, and conformational changes.^3–5^ Although difficult to study experimentally, hydration has been shown to support protein dynamics and stabilize conformational transitions.^6–8^ Hydration can also influence the affinity and thermodynamics of protein-ligand interactions.^5,9,10^ These effects may be particularly important in allosteric systems, which undergo conformational transitions in response to ligand binding.^11,12^ Classic models described allostery as rigid body movements from a low affinity (T) to high affinity (R) state. Modern models expand this view by emphasizing the dynamic nature of allostery, in which the macroscopic transition from the T state to the R state reflects changes in the populations and dynamics of underlying conformational microstates.^13,14^ These dynamics can be driven by thermodynamic or kinetic properties based on system properties such as local side-chain fluctuations to intrinsically disordered regions.^13,15,16^

A classic allosteric model is found in the molecular chaperonin, GroEL.^17–19^ GroEL is a tetradecamer with two back-to-back heptameric rings.^20^ Each monomer contains an equatorial, intermediate, and apical domain.^20^ ATP binds to the equatorial domain, triggering a rise and rotation in the apical domain, with the intermediate domain acting as a hinge.^21^ These ATP-driven motions produce the extended R state required for GroES association and substrate encapsulation, connecting nucleotide binding to a biologically important conformational response. GroEL exhibits nested cooperativity, with positive intra-ring cooperativity and negative inter-ring cooperativity.^19^ Although GroEL has been viewed as a classic allosteric system, recent studies uncovered the conformational dynamics associated with the rigid body motions.^22^ Additionally, GroEL has a well-described single-ring mutant (SR1) that allows for investigation of the ATP and folding cycle without interference from the second ring.^23^ The use of SR1 has enabled in-depth observations about the folding cycle and ATP-driven allosteric transitions.^9,22–27^ Under some conditions, the SR1 cavity can accommodate larger substrates than double-ring GroEL, consistent with greater conformational flexibility.^24^ These factors make SR1 a favorable model for studying how hydration influences allosteric transitions and the associated dynamics.

Protein dynamics are an integral component of allosteric transitions; factors that influence these motions are of great interest. Although recent studies have emphasized the role of solvent in conformational states and ligand binding, the role of hydration in allosteric transitions remains poorly understood.^28^ Native mass spectrometry (nMS) provides a powerful approach for investigating this relationship, as it can resolve intermediate ligand-bound states while preserving noncovalent protein complexes.^2,9,27,29–31^ Native MS measurements rely on volatile buffers, including alkylammonium-based buffers, to minimize salt adduction, while charge-reducing buffers such as ethylenediamine diacetate (EDDA) lower observed protein charge states and improve the analysis of large protein complexes.^32,33^ Buffer components can also influence protein stability and dynamics in solution.^32,34^ Sun et al. reported that EDDA suppressed ADP binding to SR1, with measurements consistent with greater conformational dynamics in ammonium acetate (AmAc) than in EDDA.^27^ However, ATP hydrolysis was previously reported in AmAc but not in EDDA.^35^ EDDA was therefore selected to examine ATP binding while avoiding hydrolysis. These observations suggest that the MS-compatible buffer environment may alter protein-solvent interactions and raise questions about how the resulting behavior compares with that observed in conventional buffers.

To probe the hydration shell around a protein surface, the replacement of H_2_O with D_2_O has been recently employed as it changes key properties such as hydrogen bond strength, ionic strength and temperature-dependent viscosity.^9,36–38^ By altering these key properties, it is possible to investigate the role of hydration in allosteric transitions. Recent work has utilized this method to uncover the role of hydration in ADP binding to SR1.^9^ Although nMS resolves successive ATP-binding events and their thermodynamics,^35^ it does not directly report how conformational microstates interconvert. Single-molecule Förster resonance energy transfer (smFRET) in combination with photon-by-photon Hidden Markov Modeling (H_2_MM) can distinguish conformational microstates and probe exchange between them. Using smFRET and H_2_MM, Liebermann et al. showed that ATP binding redistributes the populations of rapidly interconverting microstates in SR1 allostery.^22^ In the present study, smFRET measurements of conformational states and H_2_MM microstate dynamics are paired with nMS measurements of stepwise ATP-binding thermodynamics to examine how hydration influences ATP-driven allosteric transitions in SR1. ATP binding and ATP-driven conformational dynamics were examined in EDDA prepared in H_2_O and D_2_O. Together, these measurements provide complementary thermodynamic and kinetic insight into how hydration influences ATP-driven allosteric transitions.

**Figure 1.**
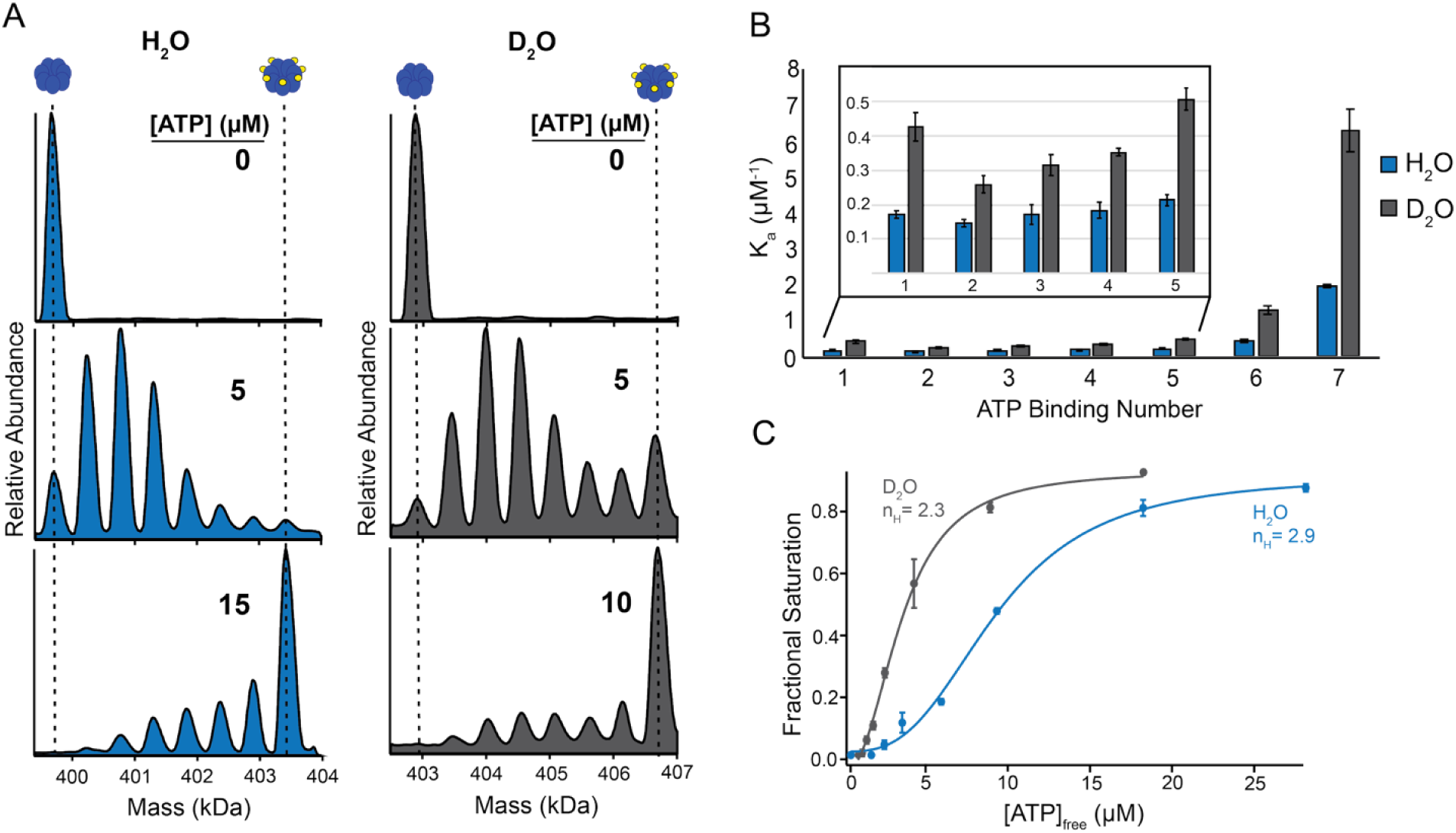
D2O increases the mean ATP binding affinity of SR1 in EDDA. **A**) Deconvolved native ion mass spectra of 1µM SR1 in H2O (blue) and D2O (grey) with varying concentrations of ATP. Both spectra were acquired in 200mM EDDA with 1mM MgAc2. **B**) Bar plots demonstrating intrinsic Ka of individual ATP binding events in H2O (blue) and D2O (grey). **C**) Hill plots of SR1 in H2O (blue) and D2O (grey) with Hill coefficients of 2.9 and 2.3 and half-saturation concentrations of 9.3 µM ATP and 3.5 µM ATP, respectively.

## RESULTS

### Presence of D_2_O increases ATP binding

To examine the influence of hydration on allosteric transitions, ATP binding by SR1 was measured by nMS using EDDA prepared in H_2_O and D_2_O. Substitution of H_2_O with D_2_O alters several properties of SR1-ATP binding, including cooperativity, binding affinities, and the associated thermodynamic signature. These results highlight the influence of hydration on the known transition between the low nucleotide affinity (T) and high nucleotide affinity (R). The presence of D_2_O lowers the concentration of ATP necessary to saturate the ring (**Figure 1A**). The lower Hill coefficient is indicative of a slight decrease in cooperativity, suggesting that D_2_O increased the affinity for the R-state. At 5µM ATP, fully saturated rings accounted for approximately 3% of the SR1 population in H_2_O compared with 10% in D_2_O. This difference became more pronounced at higher ATP concentrations: 56% of SR1 was fully saturated at 10 µM ATP in D_2_O, whereas only 47% was fully saturated at 15 µM ATP in H_2_O. Both H_2_O and D_2_O support the known intra-ring positive cooperativity, with D_2_O displaying a slight decrease in positive cooperativity. In H_2_O, the Hill coefficient (n_H_= 2.9) and half-saturation (9.3 µM) point are slightly higher than previous bulk experiments (**Figure 1C**). A potential explanation is the change in buffer system with lack of cation and change in pH. In the same conditions, buffer with D_2_O has a slightly lower Hill coefficient (n_H_= 2.3) and a decreased half-saturation (3.5 µM), indicative of a decrease in positive cooperativity but is similar to previous bulk experiments (**Figure 1C**). Consistent with the decreased cooperativity, D_2_O samples have 2-4 fold increase in binding affinity to ATP across binding events (**Figure 1B**). Despite these differences in binding, the average charge states (Z_avg_) of the corresponding SR1-ATP complexes were comparable in H_2_O and D_2_O (Figure S1). Similar net charges can arise from different protonation microstates.^39^ This is a similar trend to previously reported ADP binding, with a more significant change between H_2_O and D_2_O displayed with ATP binding. This result is likely due to decreased cooperativity and binding of ATP to the GroEL ring that has been previously reported.^40^ Together, these results suggest that D_2_O shifts the ATP-dependent equilibrium toward the higher-affinity R-like ensemble. This observation prompted investigation of whether the solvent also alters the underlying conformational dynamics.

**Figure 2.**
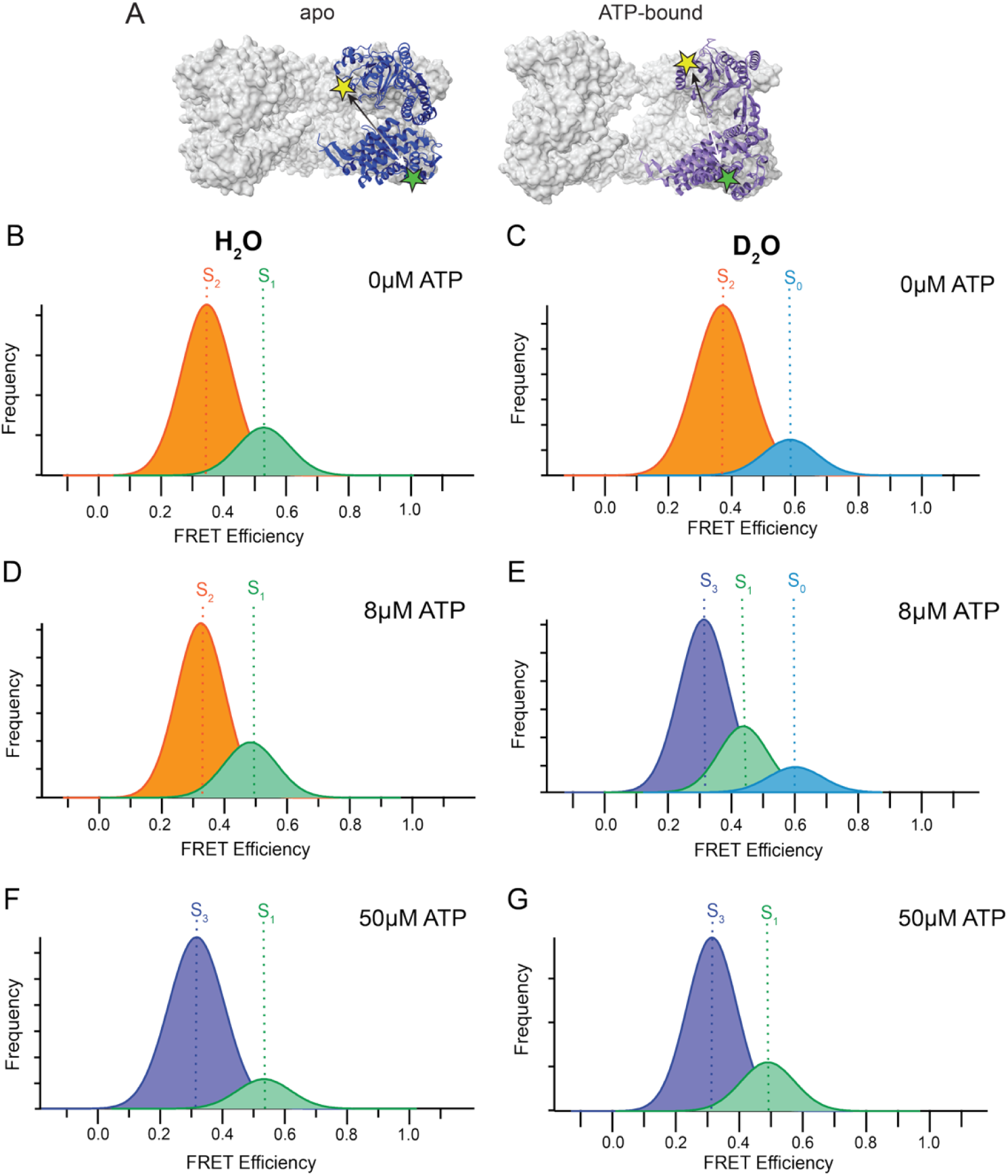
Substitution of H2O with D2O alters how microstates of the SR1 ring respond to ATP. **A**) Schematic of smFRET assay used to probe the conformational distribution of SR1 in response to ATP. Observed smFRET efficiencies for SR1 in native mass spectrometry buffer (200 mM EDDA, 1 mM MgAc2), made in either H2O (**B, D, F**) or D2O (**C, E, G**), were fit to minimal multi-state Gaussian distribution models (Figure S2). In the absence of ATP, in both H2O (**B**) and D2O (**C**), SR1 is well described by a two-state distribution. For H2O that consists of a high (S1) and an intermediate (S2) FRET state whereas D2O has the intermediate S2 state with a higher FRET state S0. (**D,E**) While addition of 8 µM ATP results in no change in the observed microstate distribution for SR1 in H2O, a third, low FRET (S3) state and intermediate S1 appears in D2O. (**F-G**) At saturating concentrations of ATP (50 µM), the intermediate (S2) FRET state disappears and is replaced by a low FRET (S3) state, both in H2O and D2O. There is also a loss of S0 in D2O at saturation.

### Buffer influences interconversion kinetics between microstates

To determine whether the solvent-dependent differences in ATP binding observed by nMS were accompanied by changes in conformational dynamics, SR1 microstate populations and their interconversions were examined by smFRET across ATP concentrations (**Figure 2A**). The combination of smFRET with nMS provides insight into the conformational dynamics and microstate distribution as a function of ATP concentration to examine the contribution of the hydration shell in the allosteric conformational changes. For the SR1 labeling geometry shown in **Figure 2A**, higher FRET efficiency (*E*) indicates a shorter donor–acceptor distance, consistent with a more closed conformation. In the apo state, both H_2_O and D_2_O populate two microstates though in D_2_O there is a higher FRET microstate that is absent in H_2_O. In D_2_O, S_0_ has *E* of approximately 0.60, and S_2_ has *E* = 0.35, whereas in H_2_O, S_1_ has *E* = 0.52 and S_2_ has *E* = 0.37 (**Figure 2B,C**). The higher FRET apo microstate observed in D_2_O SR1 is consistent with a more closed conformation than in H_2_O and may reflect differences in hydration supported conformational states. Interestingly, at 8µM ATP there is no apparent change in microstate population in H_2_O, behavior distinct from that previously described in H_2_O-based HEPES buffer (**Figure 2D**).^41^ In D_2_O there are three microstates with an S_3_ microstate becoming dominant (**Figure 2E**). At ATP saturation, the differences between H_2_O and D_2_O diminish, and the S_3_ population is centered at *E* = 0.30 in both solvents, consistent with a more open ATP-bound conformation (**Figure 2F,G**). Previous observations demonstrated a change in FRET efficiency in the ATP bound state around 0.05,^41^ however the shift in H_2_O EDDA solution is less pronounced, suggesting a potential inhibition of conformational change by EDDA. Conformational inhibition by EDDA has been previously modeled in predicted interactions of EDDA with the apical and intermediate domains.^42^

To gain greater insight into the dynamics between microstates, we employed H2MM.^1^ In H_2_O, conversion into the low-FRET state proceeds more slowly (*τ* ≈ 3 msec) than transitions out of this state into the intermediate FRET state (*τ* ≈ 1 msec; **Figure 3A**). Previous smFRET experiments observed saturated state distributions and sub-millisecond dynamics once the ATP saturation reached 8 µM ATP.^22,41^ However, in H_2_O EDDA, the shift in microstate dynamics upon ATP binding are much more modest, with the interconversion rate between the low and intermediate FRET states approximately balanced with interconversion times between 1.6-1.8 msec (**Figure 3A-B**). The requirement for higher ATP concentrations to achieve saturation in EDDA was expected, based on the shift in half saturation in EDDA relative to other bulk experiments with the presence of a cation.^43^ In the absence of ATP, the D_2_O sample has similar transition rates to those observed in H_2_O, with slow transitions into a low-FRET state and more rapid transitions into an intermediate FRET state (**Figure 3C**).

Remarkably, addition of 8µM ATP in D_2_O results in an expansion in the number of microstates visited by the SR1 subunits (**Figure 3C**). Transitions into the lowest FRET state and the highest FRET state remain slower (*τ* ≈ 3 msec) while transitions into the intermediate FRET state becoming more rapid (*τ* ≈ 1.3-1.8 msec). At saturating concentrations of ATP in D_2_O, the observed microstate distributions collapse back to two states that display slightly faster interconversion dynamics (*τ* ≈ 1.3 msec) to what is observed in H_2_O under the same conditions (*τ*≈ 1.6-1.8 msec; **Figure 3B,D**). Importantly, in both H_2_O and D_2_O, the observed microstate interconversion rates are slower than what was previously reported in H_2_O-based HEPES buffer, suggesting a potential impact of EDDA on SR1 dynamics.

**Figure 3.**
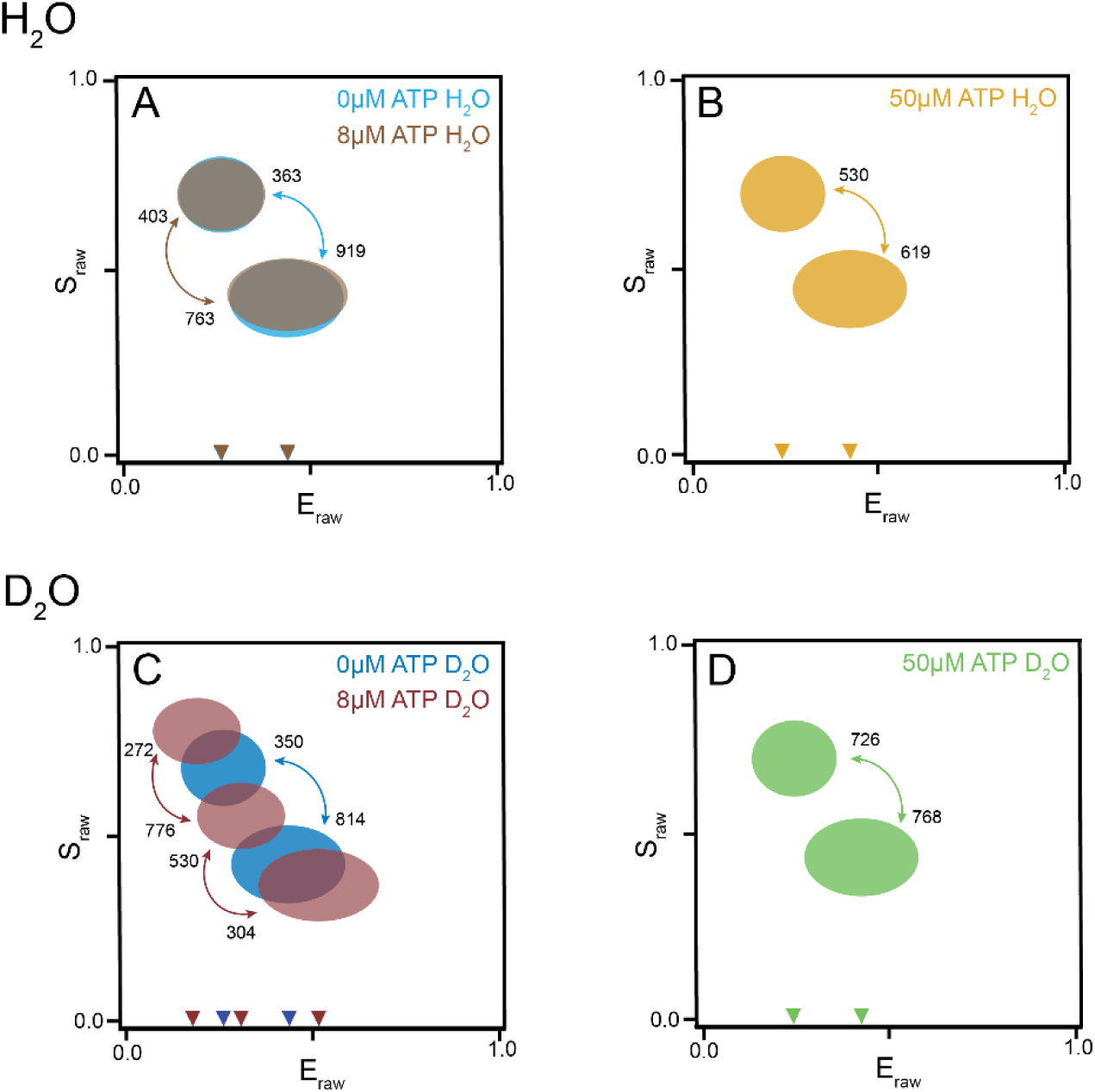
Microstate interconversion dynamics of SR1 are distinct in H_2_O and D_2_O. Fluctuations of the SR1 smFRET efficiency were modeled as Markovian state transitions using mpH2MM.^1^ Single burst transfer efficiencies (E_raw_) and associated stoichiometries (S_raw_) are shown as simplified distributions in H_2_O (**A ,B**) and D_2_O (**C, D**). Colored regions circumscribe the 0.95 boundary of burst events identified by dwell-based H2MM analysis, with arrows showing transitions between microstates. Numbers next to each arrowhead indicate the corresponding transition rate constant (s^-1^) into the state to which the arrow points. (**A**) In EDDA made in H_2_O transitions into the low FRET state with a fast transition from the midFRET state that is maintained upon addition of 8µM ATP. Under saturating conditions of ATP at 50µM in H_2_O (**B**) there are increased transitions between microstates. In D_2_O (**C**), there are slow dynamics into the low FRET state and fast dynamics into the mid FRET. Under saturating conditions of ATP, in D_2_O **(D)** there are faster dynamics than exhibited by H_2_O.

**Figure 4.**
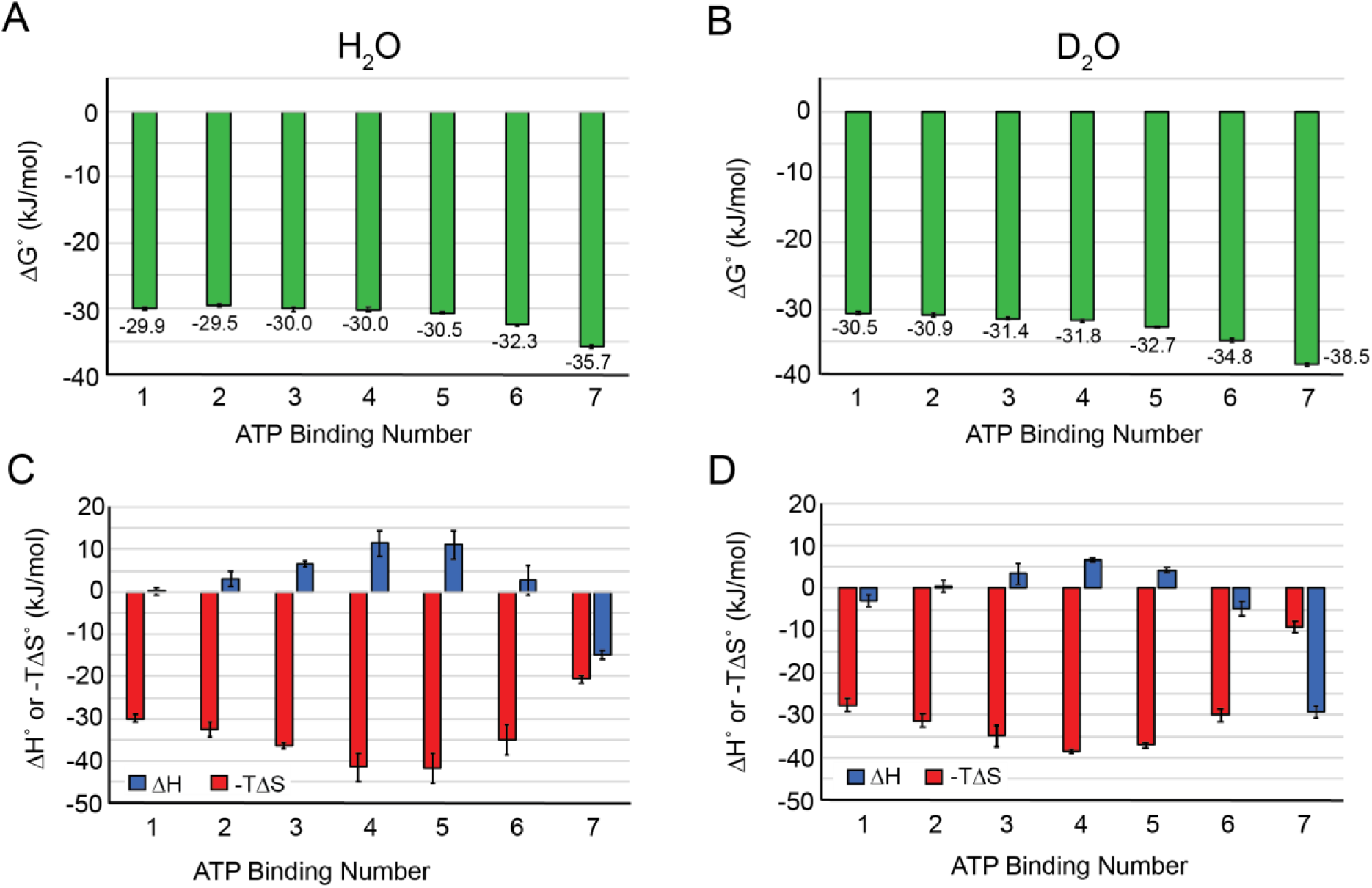
Distinct thermodynamic signatures of ATP binding in H2O and D2O. Stepwise changes in binding free energies (ΔG) in H2O (**A**) and D2O (**B**) were calculated from the corresponding association constants. Enthalpic (ΔH) and entropic (−TΔS) contributions in H2O (**C**) and D2O (**D**) were obtained by nonlinear van’t Hoff analysis.^2^ All thermodynamic values are reported at 25 °C. The first six binding events were predominantly entropy-driven in both solvents. Relative to H2O, the smaller favorable entropic contributions in D2O were accompanied by smaller unfavorable enthalpic contributions. At the seventh binding event, the enthalpic and entropic contributions were nearly balanced in H2O, with entropy remaining slightly more favorable, whereas binding was predominantly enthalpy-driven in D2O.

### D_2_O alters the thermodynamic contributions of SR1-ATP binding

To complement the conformational dynamics observed in H_2_O and D_2_O, the thermodynamic contributions of ATP binding were determined using a van’t Hoff analysis (Figure S3). The change of free energy of binding in H_2_O from the first binding event to the last has a ΔΔG of 5.8 kJ/mol while in D_2_O the ΔΔG of 8.0 kJ/mol (**Figure 4A-B**). Both samples demonstrate positive cooperativity with an increase in ΔΔG known to be associated with the T to R transition. The ΔΔG progression in both H_2_O and D_2_O approximately follows the predictions of the Monod-Wyman-Changeux (MWC) model and is consistent with positive cooperativity and the T-to-R transition (Figure S4). Fitting of the step-wise ΔΔG progression using the classical MWC model suggests relative stabilization of the T-state and increased ATP affinity for the R-state in D_2_O. Van’t Hoff analysis was then applied to extrapolate the enthalpy and entropy for each binding event as previously described.^2,27,35^ ATP binding remained predominantly entropy-driven until the final binding step in both solvents; however, D_2_O produced a smaller favorable entropic contribution accompanied by a reduced enthalpic cost (**Figure 4C-D**). The largest difference occurred during the last binding event, which remained entropy-dominated in H_2_O but became enthalpy-dominated in D_2_O (**Figure 4C-D**). This shift toward enthalpy-driven binding in D_2_O suggests that hydration plays a role in the thermodynamics of nucleotide binding and the associated allosteric transitions.

## DISCUSSION

In this study, the role of hydration in the ATP-driven allosteric transition of SR1 was examined. Substitution of H_2_O with D_2_O increased the stepwise ATP binding affinities and decreased intra-ring cooperativity, as shown in **Figure 1A** and Figure S4. This observation is similar to what has been previously observed where the absence of the C-terminal tails increased binding affinity and decreased cooperativity.^41^ Stronger ATP binding in D_2_O is consistent with greater affinity for the R-like ensemble, consistent with the MWC model. Changes in the conformational microstates associated with ATP binding were monitored using smFRET. Although similar dominant microstates were populated in both solvents, apo SR1 in D_2_O populated a microstate in a more closed conformation. D_2_O has been reported to stabilize protein conformations and reduce flexibility in some systems,^44^ effects that may help explain why the more closed apo microstate S_0_ was resolved only in D_2_O. Upon ATP addition, SR1 exhibited slower conformational dynamics in H_2_O and faster interconversion of microstates in D_2_O. Under both apo and ATP-bound conditions, however, SR1 displayed slower interconversion dynamics in EDDA than reported in previous measurements using a HEPES buffer.^22^ Extraction of the per-site ATP binding free energies revealed more favorable binding in D_2_O, consistent with the increased affinity of the R-like state. The enthalpic and entropic contributions to individual ATP binding events followed a similar trend in both solvents except during the final ATP binding event. In the final step, H_2_O exhibited nearly equivalent entropic and enthalpic contributions, while D_2_O was largely enthalpically driven. Overall, D_2_O produced a lower entropic contribution accompanied by a reduced enthalpic cost. The observed changes in binding enthalpy and entropy are consistent with differences in hydration-shell organization between H_2_O and D_2_O.^38^

These observations suggest that hydration contributes to the dynamics and stabilization of allosteric transitions. The results are consistent with the hypothesis that EDDA perturbs the hydration shell, mimicking a comparatively ‘semi-dry’ protein environment. D_2_O may partially suppress these effects by strengthening the solvent hydrogen bond network with the protein. Consistent with this interpretation, Burningham et al. observed substantially lower intact protein deuterium uptake for transthyretin in EDDA than in other commonly used nMS buffers, as well as reduced conformational heterogeneity. These findings demonstrate that EDDA can alter protein-solvent interactions, hydration, and protein dynamics.^45^ The allosteric transition from the T to R state is well described by the movement of the apical and intermediate domains. Disruption of the hydration shell around these domains offers a possible explanation for the differences in conformational dynamics and ATP binding. Previous studies have similarly highlighted the importance of hydration water in supporting protein dynamics and conformational changes.^6,7^ A recent study also predicted interactions between EDDA and the apical and intermediate domains of GroEL.^42^ The predicted EDDA interactions with the apical and intermediate domains are consistent with a model in which EDDA perturbs the hydration shell, contributing to slower conformational exchange and altered ATP-binding thermodynamics.

The large-scale movements of GroEL induced by ATP binding have been well-described by the rise and rotation of the apical domains.^46,47^ This movement increases exposure of hydrophobic residues that bind misfolded protein, followed by GroES. A recent study demonstrated that the C-terminal tails that reside in the bottom of the cavity are entropic drivers of this transition and tune the allosteric response of the GroEL ring to ATP binding.^41^ Although this mechanism represents an important component of the GroEL cycle, the role of hydration associated with the allosteric transition was not explored. The greater affinity for the R-like state in D_2_O inferred from the MWC analysis may arise from the lower thermodynamic cost of organizing water around hydrophobic residues exposed during the transition. Previous work suggested that D_2_O behaves similarly to cold water,^9^ with a reduced thermodynamic cost for organizing water around hydrophobic regions. A precedent for hydration changes accompanying allosteric activation comes from rhodopsin, where Chawla et al. reported water uptake during formation of the active state.^48,49^ Although the SR1 measurements do not distinguish water uptake from release, the solvent dependence of the seventh ATP-binding event is consistent with hydration reorganization as the ring reaches full occupancy.

To assess how EDDA influences SR1 dynamics, conformational exchange was monitored using smFRET. Previous observations indicated that addition of ATP increases dynamics between microstates. The decreased dynamics across apo and ATP-bound states in EDDA are consistent with alteration of the SR1 hydration shell. These results are consistent with a model in which hydration smooths the energy landscape associated with the transition from the T to R state. Within EDDA, faster microstate exchange at ATP saturation in D_2_O than in H_2_O is consistent with an influence of the solvent hydrogen-bond network on conformational dynamics. The strengthened network in D_2_O may allow the protein to remain hydrated in the presence of EDDA, thereby supporting the dynamics associated with the allosteric transition. However, D_2_O does not completely absolve the effects of EDDA as the transition rates in the apo state remain the same as in H_2_O. Additionally, SR1 in D_2_O does not exhibit the same transition rates reported in previous studies using HEPES buffer.^41^ It is possible the greater viscosity of D_2_O may contribute to the slower dynamics observed in the ATP bound state.^50^

The ability of water to support allosteric transitions has been demonstrated in the classic example of hemoglobin.^13^ While this study doesn’t define the number of water molecules that stabilize the R-like state, it suggests that hydration may play a role in stabilizing the allosteric transition and its associated dynamics. The ATP concentration required for saturation was higher in EDDA, potentially due to EDDA disrupting the hydration shell; however, an allosteric response was still observed. The observed cooperativity is similar to that reported in conventional bulk solutions, whereas the increased half-saturation concentration demonstrates the influence of hydration in ligand binding. In D_2_O, the altered hydration environment enhances ATP binding, further supporting a role for hydration in mediating protein-ligand interactions.

The observed hydration-dependent dynamics and thermodynamic contributions are consistent with the model in which translational water supports protein motions.^6,7^ The combined measurements in SR1 suggest that hydration can influence both ATP-binding thermodynamics and the conformational dynamics associated with the T to R transition. These findings highlight the role of water in allostery and its associated dynamics. Hydration is critical for supporting conformational changes in soluble proteins, whereas dehydration commonly reduces protein activity and restricts conformational motion. Given the importance of hydration to soluble and intrinsically disordered proteins, a fascinating question is how hydration in the cell influences protein conformational states and ligand binding.

## CONCLUSION

The combination of nMS and smFRET revealed how the hydration environment influences the thermodynamics and kinetics of ATP-driven SR1 allosteric transitions.^36^ Molecular simulations predicted that EDDA interacts with the apical and intermediate domains, which are critical for allosteric motions.^42^ These predicted interactions, together with the increased ATP half-saturation concentration and slower microstate interconversion relative to previous measurements in HEPES,^22,41^ support a model in which EDDA perturbs the hydration environment and dampens the allosteric response to ATP. This interaction is predicted to disrupt ADP binding and cooperativity by altering conformational state changes. The predicted EDDA-GroEL interactions suggest one way the buffer could perturb the hydration environment and influence the allosteric response to ATP. Within EDDA, D_2_O increased ATP-binding affinity and accelerated microstate interconversion in the presence of ATP, while lowering the half-saturation concentration and fitted Hill coefficient relative to H_2_O. These changes are consistent with the stronger hydrogen-bond network of D_2_O modifying the hydration environment and facilitating ATP-dependent conformational exchange. Although the observed dynamics did not fully recover those previously reported in a conventional buffer,^41^ the partial restoration emphasizes the importance of the solvent hydrogen-bonding network in the kinetics of the allosteric transitions.

D_2_O altered the thermodynamic contributions to ATP binding, consistent with previous results that indicated that hydration modulates SR1-ADP binding.^9^ ATP binding remained predominantly entropy-driven through the first 6 binding events in both solvents. In D_2_O, both the favorable entropic contributions and the unfavorable enthalpic contribution were reduced. Differences in hydrogen bonding between H_2_O and D_2_O may alter how the hydration shell reorganizes during ATP binding, affecting both enthalpic and entropic contributions. The largest difference between H_2_O and D_2_O is observed with the 7^th^ ATP binding, where binding remained slightly entropy-dominated in H_2_O and became largely enthalpy-driven in D_2_O. The increased enthalpic contribution at the final binding event may reflect stabilization of the fully ligated R-like ensemble following conformational changes induced by earlier ATP binding. Changes in the exposure and solvation of protein surfaces could produce more favorable hydrogen-bonding interactions in D_2_O while imposing a greater entropic cost associated with structured hydration. These changes cause increased exposure of hydrophobic residues in the apical domains and C-terminal tails, which require the formation of structured water.^51^ D_2_O is proposed to behave like cold water, making the formation of structured water more favorable than with H_2_O. Collectively, the thermodynamics and kinetics demonstrate the importance of the hydration shell in SR1 allosteric transitions. The hydration shell is important for modulating the dynamics between microstates and thermodynamic contributions of the transition toward the extended R-like ensemble required for GroES association.

## METHODS

### Protein Expression and Purification

SR1 and the double Cys mutants of SR1(E225C/D428C) were purified as described previously^52,53^. Briefly, each protein was expressed from IPTG-driven promoters using *E. coli* BL21. Cells were pelleted by centrifugation, resuspended in lysis buffer (50 mM Tris pH 8.0, 0.5 mM EDTA, 2 mM DTT, 20% sucrose), shear ruptured using a Microfluidizer LM-20 (Microfluidics) and centrifuged (35,000x g) to remove cell debris. The clarified lysate was then loaded onto a Fast Flow Q (Cytiva) anion exchange column in 50 mM Tris pH 7.4, 0.5 mM EDTA, 2 mM DTT, which was developed using a linear NaCl gradient. SR1-containing fractions were combined and dialyzed against 50 mM Bis-Tris pH 6.0, 12.5% MeOH, 0.5 mM EDTA, 50 mM KCl, 2 mM DTT, then loaded onto a second, dedicated Fast Flow Q stripping column in 50 mM Bis-Tris pH 6.0, 12.5% MeOH, 0.5 mM EDTA, 2 mM DTT, which was developed using a linear NaCl gradient. SR1-containing fractions were combined and further stripped of adhering contaminants by batch washing (with gentle agitation under an argon atmosphere) with Affigel Blue resin (50-100 mesh, 150-300µm; BioRad) for 15-20 hours at 4 °C in 50 mM Bis-Tris pH 6.0, 12.5% MeOH, 0.5 mM EDTA, 2 mM DTT. Single ring oligomers were then separated from contaminating endogenous GroEL tetradecamer using an S300 gel filtration column equilibrated in 25 mM Tris pH 7.4, 100 mM KCl, 0.5 mM EDTA, 2 mM DTT). Samples of purified SR1 was concentrated to 10-20 mg/ml, supplemented with glycerol to a final concentration of 15% (v/v), snap frozen in liquid N_2_ and stored at -80 °C.

### Protein Labeling

SR1(E225C/D428C) was fluorescently labeled essentially as previously described ^22^. Briefly, samples of SR1(E225C/D428C) was buffer exchanged into reaction buffer (50 mM Tris pH 7.4, 100 mM KCl, 0.5 mM EDTA, 0.1 mM TCEP) using a PD-10 desalting column. Solutions of AlexaFluor-488-maleimide (AF488) and AlexaFluor-594-maleimide (AF594; ThermoFisher) were prepared from dry powder in anhydrous N,N-dimethylformamide immediately prior to use. Protein samples (5-10 mg/ml final protein concentration) were first mixed with (100-200 µM final dye) AF594 (final AF594:site mixing ratio of 1.2:1) for 45 min at 25 °C with constant stirring in the dark. Samples were then supplemented with AF488 (100-200 µM final dye; mixing ratio of 1.2:1) and incubated in the dark at 25 °C for an additional 45 min with stirring. The reaction was quenched by the addition of 5 mM glutathione followed by an additional incubation in the dark for 30 min. Unreacted dye was removed using a PD-10 desalting column equilibrated with storage buffer (50 mM Tris pH 7.4, 100 mM KCl, 0.5 mM EDTA, 2 mM DTT). Concentrated samples of labeled SR1(E225C/D428C) was then mixed into disassembly buffer (4 M deionized urea, 50 mM Bis-Tris pH 6.0, 1 mM DTT) and incubated at 25 °C for 30 minutes to dissociate SR1 into monomers. Dissociated samples were loaded onto a MonoQ 5/50 column (Cytiva) equilibrated in the same buffer and developed using a linear NaCl gradient. Purified double-labeled SR1(E225C/D428C) monomers were collected and immediately mixed with excess (1:100) unlabeled and dissociated SR1 monomers, which had been subjected to the same urea buffer dissociation protocol above. Re-assembly of SR1 rings containing, at most, a single, labelled SR1(E225C/D428C) subunit was carried out by overnight dialysis of mixed samples into reassembly buffer (50 mM Tris pH 7.4, 0.6 M NH_4_SO_4_, 10 mM MgCl_2_, 2-5 mM ADP, 5 mM DTT) in the dark at 23 °C. Reassembled SR1 sample was centrifuged at 100,000x g to remove residual aggregates that were observed to form during reassembly. Final samples were concentrated to 10-20 mg/ml, supplemented with glycerol to a final concentration of 15% (v/v), snap frozen in liquid N_2_ and stored at -80 °C.

### Single-Molecule Förster Resonance Energy Transfer

smFRET experiments were carried out using extensively cleaned and BSA-passivated round glass No. 1.5 coverslips (Ted Pella) that were mounted and secured in a multi-well, custom-built PEEK coverslip holder. Once loaded, the coverslip holder was mounted to the stage of a four-channel, inverted single molecule Luminosa confocal microscope (PicoQuant). For each measurement, samples of labeled SR1 (containing no more than one double-labeled subunit) were diluted to a final concentration of 50-100 pM rings in 200mM EDDA (H_2_O or D_2_O), 1 mM MgAc_2_ buffer supplemented with either 25 nM unlabeled SR1 oligomer to stabilize ring assembly. D_2_O samples were exchanged for 48 hours prior to dilution for smFRET, Sample droplets (∼ 10 µL) containing the indicated concentrations of SR1, mixed with ATP were placed on the top of the coverslip and the droplet was centered on a 60x/1.2 water immerFsion objective (Olympus UPlanSApo), with a typical focal position of 7 µm into the droplet (past the upper coverslip surface). A humidifier cap was placed over the sample droplet to prevent evaporation during acquisition. Fluorescence burst data was collected from freely diffusing SR1 oligomers using pulsed interleaved excitation (PIE) at 23 °C, using a 485 nm donor excitation laser (25 µW) and a 560 nm acceptor excitation laser (35 µW), alternately pulsed at 20 MHz each. Time-correlated single photon counting (TCSPC) data was collected for the donor emission using a 520 ±35 nm bandpass filter and acceptor emission was collected using a 561 long pass filter combined with a 595 ±40 bandpass filter. Data was continuously collected for 45 min to 1 hr for each measurement and each condition was replicated a minimum of three, independent times. For all data records, the observed burst frequency was typically between 1-2 bursts/sec and the observed burst width (FWHM) was 5 ±2 msec. Background (buffer) signal levels were typically 0-0.08 counts/sec.

Corrected smFRET efficiencies used for Gaussian multi-peak fitting were calculated from raw, 2-channel correlated fluorescence burst data using the PicoQuant Luminosa software. The lower burst detection threshold was set at 1000 counts/sec and bursts were amplitude filtered using a minimum threshold of 100 total counts per burst (donor plus acceptor). Accepted bursts typically ranged from 50-200 counts per channel. The smFRET correction factors, (1) **α** - for leakage of the donor emission into acceptor detection channel, (2) ***δ*** - for direct excitation of the acceptor dye by the donor excitation laser, (3) **β** - normalization of donor and acceptor excitation intensities and emission cross-sections and (4) ***γ*** - normalization of fluorescence quantum yields and microscope channel detection efficiencies, were internally calculated using the Luminosa data acquisition software from in-sample donor-only and acceptor-only populations. Donor and acceptor laser powers were adjusted prior to full acquisition to minimize the **β** and ***γ*** correction factors. Corrected, amplitude filtered bursts from a minimum of three replicates were combined to yield total event data sets of 6000-10000 bursts (∼ 4 hours of total data collection). Multi-peak Gaussian peak fitting of the observed smFRET efficiency histograms was performed using the data processing package IgorPro (Wavemetrics) and its Gaussian multi-peak function. Gaussian components were incrementally added to the fit model until the observed fit residuals and reduced **χ**^2^ fit were minimized.

### Hidden Markov Modeling of smFRET data

Identification, processing and H2MM of smFRET data was performed using a combination of the open source Python packages FRETBursts^54^ and H2MM_C^1^. Raw, time-tagged photon data was converted to phHDF5 format prior to loading into FRETBursts. Burst events were identified using an all channel burst search algorithm, with background count levels calculated for each channel using a 30 sec sliding window across each data record. Bursts were identified using a photon count rate of m = 10 consecutive photons and a discrimination level of F ≥ 6 times the local background count rate. Identified bursts were amplitude filtered using a minimum threshold of 50 total photons (from both donor and acceptor data streams) per burst. Filtered burst data sets were then imported into a Jupyter notebook configured to implement the H2MM_C processing package to conduct both single parameter H2MM (spH2MM) and multi-parameter H2MM (mpH2MM) ^1^. Because prior studies indicated that mpH2MM yields a more robust characterization of the state distribution and interconversion kinetics, the H2MM models specified by mpH2MM were typically used for data interpretation. Model performance as a function of increasing complexity was evaluated using both the (Figures S5 and S6 C) integrated complete likelihood (ICL) and (Figures S5 and S6 D) Bayesian information criterion (BIC), with the best fit model expected to minimize these statistics.

### NMS Sample Preparation, Data Acquisition, and Data Processing

*Sample Preparation.* All chemicals including EDDA, ATP, and magnesium acetate (MgAc_2_) were purchased from Sigma-Aldrich (St. Louis, MO) and were dissolved in LC-MS grade deionized water. Each buffer had a final concentration of 200 mM after diluting from a 1 M stock solution using LC-MS grade deionized water or D_2_O purchased from Sigma-Aldrich (St. Louis, MO). All EDDA buffers (H_2_O and D_2_O) were adjusted to pH 7 using ethylenediamine. ATP sample aliquots containing 1 mM MgAc_2_ were stored at −20°C and freshly diluted with the pH-adjusted 200 mM EDDA buffer containing 1 mM MgAc_2_, then added to the protein prior to analysis. Fresh SR1 was diluted 6-fold, and buffer exchanged into the corresponding buffer containing 1 mM MgAc_2_ by using Micro Bio spin P-6 gel column (Bio-Rad) for a final protein concentration ranging from 4-6 µM. Protein concentration was measured by using UV-Vis at 280 nm. Deuterated samples were incubated at 4 °C for 48 h to allow hydrogen-deuterium exchange to reach equilibrium prior to analysis, resulting in approximately 48-51% exchange of the total exchangeable hydrogens in the complex (see Figures S7 and S8).

*Variable-Temperature nMS Analysis.* The temperature of the solution contained in the nano-ESI emitter was controlled by the home-built variable temperature device as described previously.^30^ The vT-ESI temperature suggests an error of ± 1.5 °C. Solution temperatures used for this study were 5 - 35 °C. ATP solutions at various concentrations prepared in the same buffer as SR1 were titrated into SR1 and incubated at each temperature for 1 min. Then, mass spectra were collected on a Thermo Q Exactive UHMR (ultra-high mass range) hybrid quadrupole orbitrap mass spectrometer. The resolution setting was maintained at 12500 with 5 microscans for SR1-ATP binding experiments. The capillary temperature was set to 120 °C with in-source trapping set to −180 V, and the HCD energy was set to 230. Using these conditions, no gas-phase dissociation products were observed. The acquisition time for each spectrum was set to 1 min.

*Data Processing.* UniDec was used to assign the charge states, mass, and abundance of each individual species detected in the mass spectra.^55^ Mass assignment information for all species is provided in Tables S1 and S2. The integrated signal intensities of each complex were used to fit a sequential binding model for solving dissociation constant (K_d_) values as previously described by Cong et al.,^2^ from which the apparent binding constants (or the equilibrium constant K_eq_) are obtained as the reciprocals. The intrinsic binding constants (K_a_) are obtained using the equations reported from our past studies.^27,35^ The K_a_ values were used in the nonlinear van’t Hoff analysis to determine the thermodynamic profiles with the following equations from our past studies.^27^ The Gibbs free energy for ATP binding can be calculated by using eq. 1. Enthalpy and the change in heat capacity for the binding reaction at the temperature T_0_ were derived using the nonlinear van’t Hoff equation^56^ (eq. 2), which includes a temperature-dependent heat capacity value.

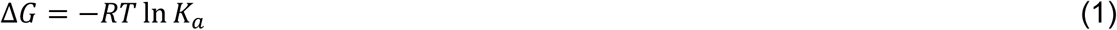

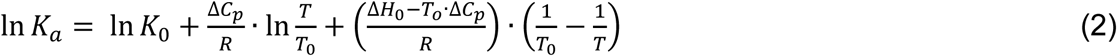

\**R* = 8.314 J·K^-1^·mol^-1^, *K_0_* is the intrinsic binding constant at *T_0_*. The magnitude of *ΔS* at *T_0_* can then be calculated from the *ΔH_0_* and *ΔG_0_* values using eq 3.

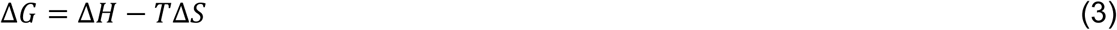

## Supporting Information

Zavg vs Temperature plots for SR1(ATP)n complexes in H2O and D2O, gaussian MultiPeak Fitting for H2O and D2O, van’t Hoff plots for SR1(ATP)n complexes in H2O and D2O, D2O reduces ATP binding cooperativity, photon-by-photon Hidden Markov Modeling for apo SR1 in H2O, photon-by-photon Hidden Markov Modeling for apo SR1 in D2O, intact hydrogen deuterium exchange of SR1, mass spectra of SR1 in H2O and D2O after 48 h, and mass assignment information of SR1(ATP)n complexes in H2O and D2O.

## Acknowledgement

Funding for this work was provided by the Robert A. Welch Foundation (Grant A-2162 to D.H.R.), National Institutes of Health (Grant R01GM134063-01 to H.R. and Grant RM1GM149374 to D.H.R.), Texas A&M University Division of Research Targeted Proposal Teams (TPT) funding program (H.R.), the Office of TAMU Vice-President for Research (D.H.R.), and the MDS Sciex Professor of Mass Spectrometry (D.H.R.).

## Notes

### Competing Interest Statement

The authors have declared no competing interest.

