## Supplementary material for "Roles of Hydration in GroEL Allosteric Transitions: A Single-Molecule FRET and Native Mass Spectrometry Study": Supplimental Information

*Designates First Author

**Corresponding authors: russell@chem.tamu.edu; hays.rye@ag.tamu.edu


### Table of Contents



| | Page |
| --- | --- |
| **Figure S1.** $Z_{avg}$ Vs. Temperature plots for $SR1(ATP)_n$ complexes in $H_2O$ and $D_2O$ | S2 |
| **Figure S2.** Gaussian MultiPeak Fitting for $H_2O$ and $D_2O$ | S3 |
| **Figure S3.** Van’t Hoff plots for $SR1(ATP)_n$ complexes in $H_2O$ and $D_2O$ | S4 |
| **Figure S4**. $D_2O$ reduces ATP binding cooperativity | S5 |
| **Figure S5**. Photon-by-photon Hidden Markov Modeling for apo SR1 in $H_2O$ | S6 |
| **Figure S6**. Photon-by-photon Hidden Markov Modeling for apo SR1 in $D_2O$ | S7 |
| **Figure S7.** Intact hydrogen-deuterium exchange of SR1 over time | S8 |
| **Figure S8.** Mass Spectrum of SR1 in $H_2O$ and $D_2O$ | S8 |
| **Table S1.** Deconvoluted mass of SR1 and SR1-$ATP_n$ in $H_2O$ and $D_2O$ | S9 |
| **Table S2.** Full width half maximum of the deconvoluted MS peaks of SR1 and SR1-$ATP_n$ complexes in $H_2O$ and $D_2O$ | S9 |

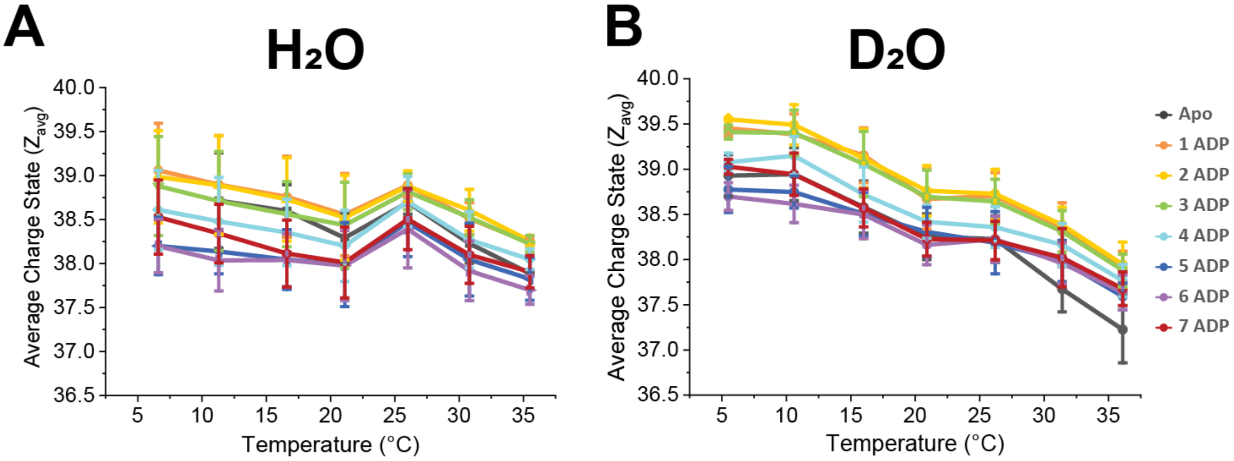


**Figure S1.** Effects of solution temperature contained in the ESI emitter on the average charge state ($Z_{avg}$) for $SR1(ATP)_n$ ($n$ = 1-7) in (**A**) $H_2O$ with 7 μM ATP and (**B**) $D_2O$ with 5 μM ATP.

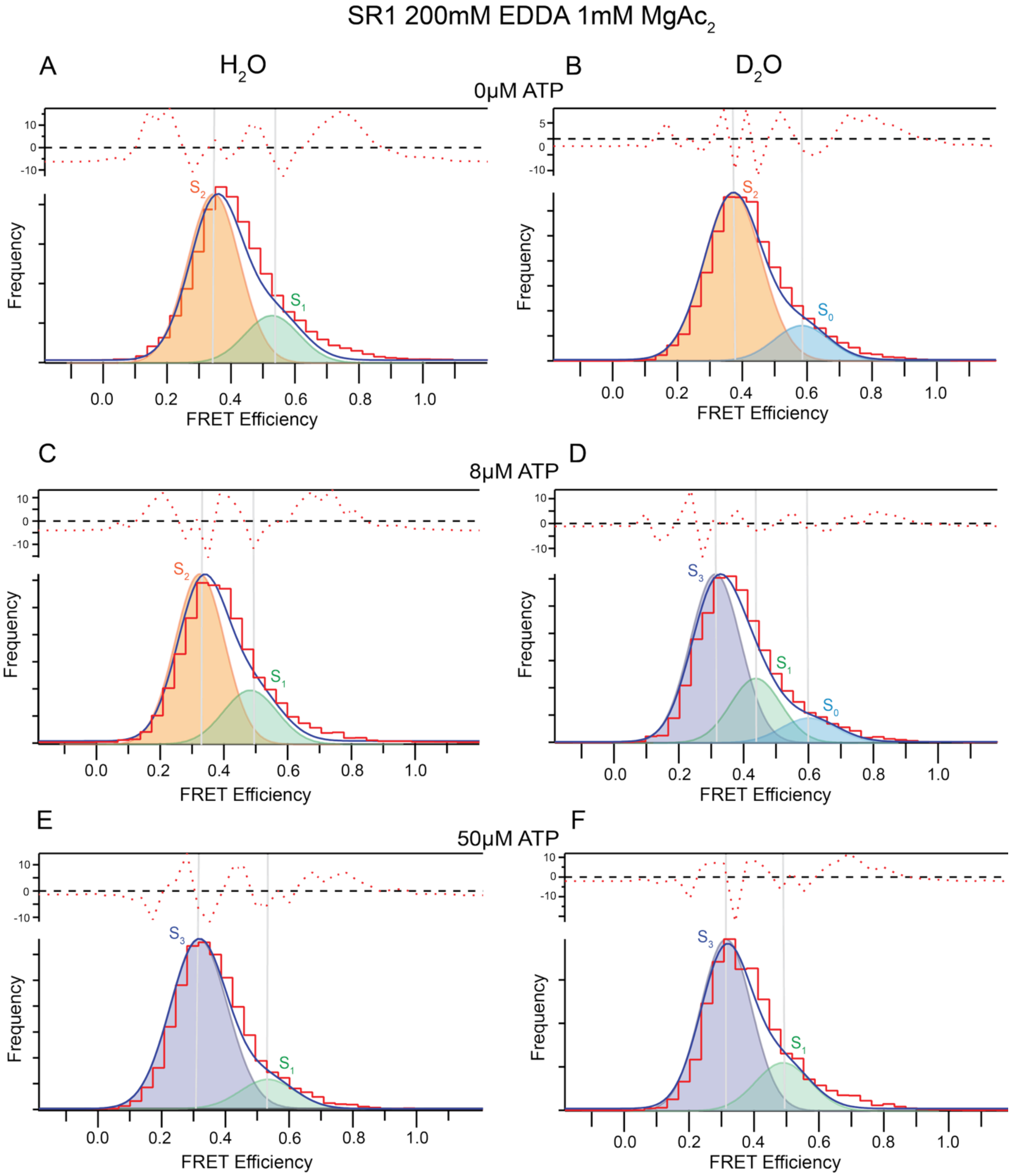


**Figure S2.** Minimal Gaussian multipeak fitting of SR1 in 200mM EDDA 1mM MgAc with 0µM ATP, 8µM ATP, 50µM ATP in $H_2O$ (A,C,E) and $D_2O$ (B,D,F).

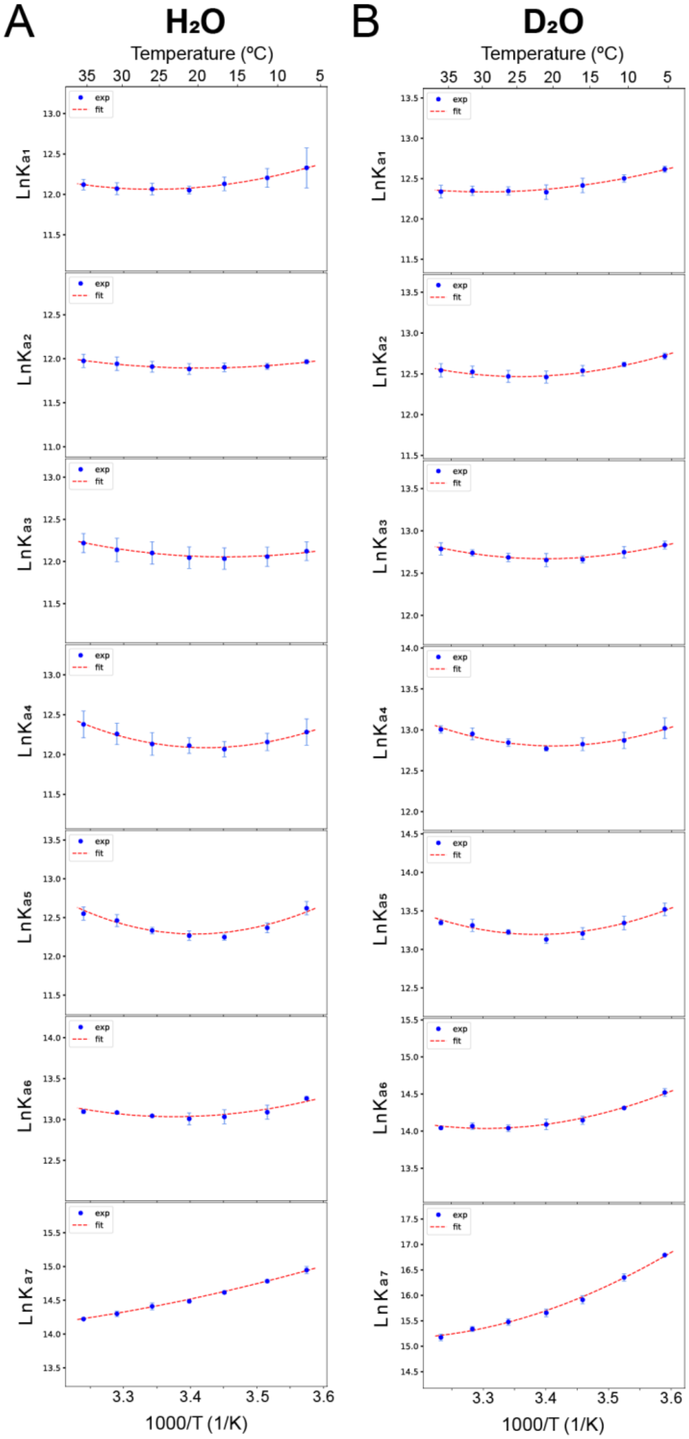


**Figure S3.** Van’t Hoff plots of $SR1(ATP)_n$ binding in $H_2O$ and $D_2O$ used for the thermodynamic analysis.

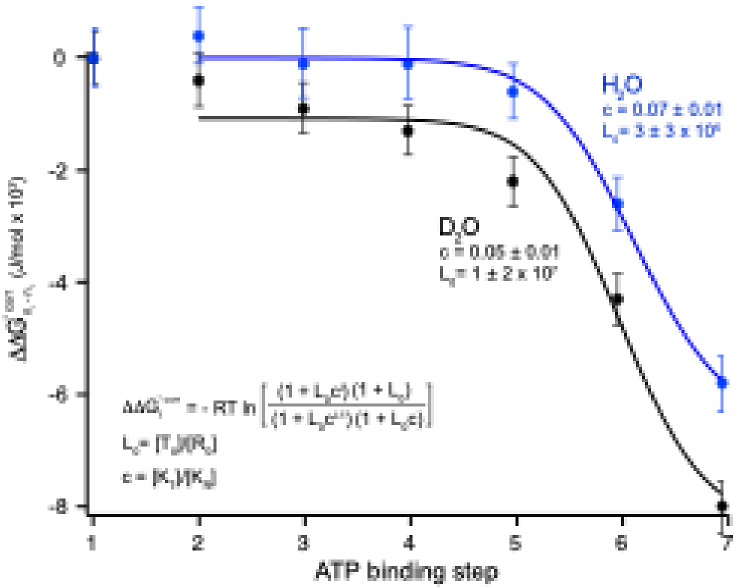


**Figure S4. $D_2O$ reduces ATP binding cooperativity.** Free energy differences derived from macroscopic ATP binding event (Figure 4A-B) were corrected for the statistical contribution of ligand number and then referenced to the first ($n_i=1$) ATP binding step ($\Delta\Delta G^{\circ}{}_{i}{}^{,corr}$). The resulting step-wise free energy changes were plotted as a function of ligand binding event for $H_2O$ (blue) and $D_2O$ (black) and fitted to the canonical Monod-Wyman-Changeaux (MWC) model (inset), in which the ratio of the T and R macro-state concentrations in the absence of ATP ($L_0$) and ratio of the T and R subunit affinities (C) are the only adjustable parameters. The relative stability of the T-state decreases three-fold in $D_2O$.

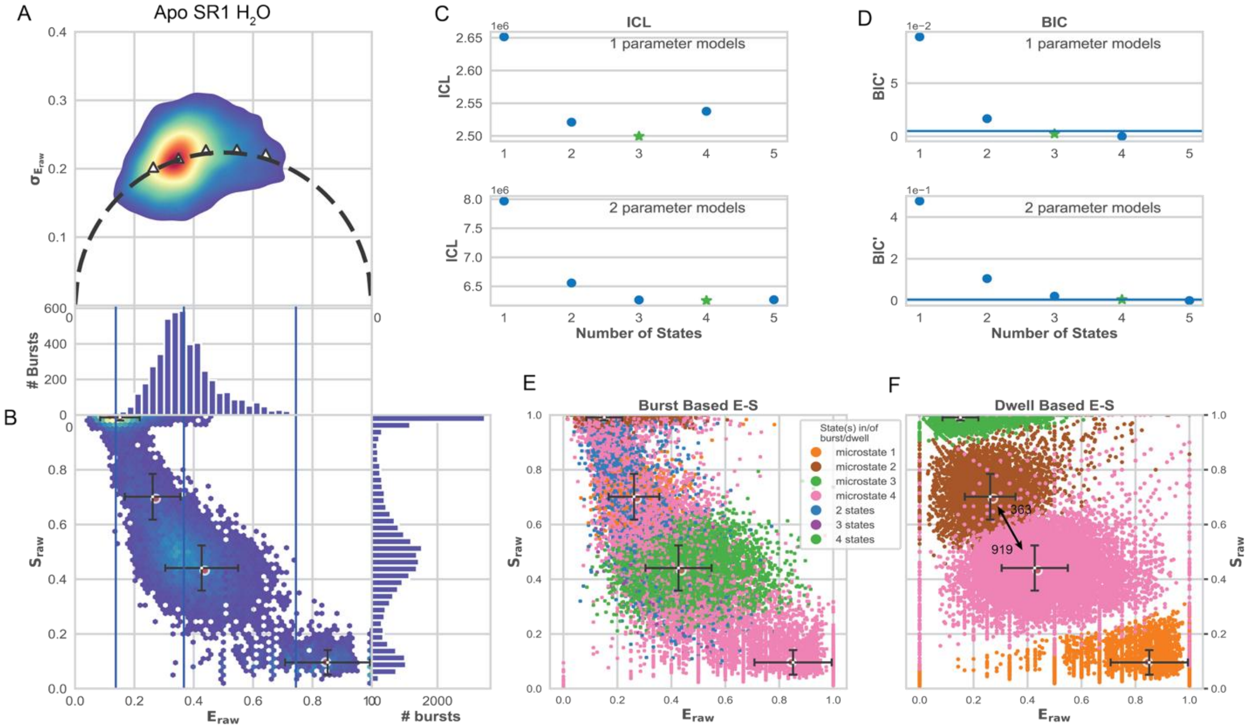


**Figure S5.** A) smFRET burst variance analysis (BVA) of bursts for apo SR1 in $H_2O$ identified by an all channel burst search. B) Stoichiometry (S) versus FRET Efficiency (E) plot of raw smFRET burst data. H2MM analysis was performed with spH2MM (C and D upper) and mpH2MM (C and D lower). Model complexity was evaluated with (C) integrated complete likelihood (ICL) and (D) Bayesian information criterion (BIC) methods. The star identifies the minimum number of states identified by each analysis. E) Burst-based and F) dwell-based plots of smFRET bursts colored by microstate identifications. The centroid is shown by red and white dots with error bars representing the standard deviation of the S and E values from the Viterbi analysis.

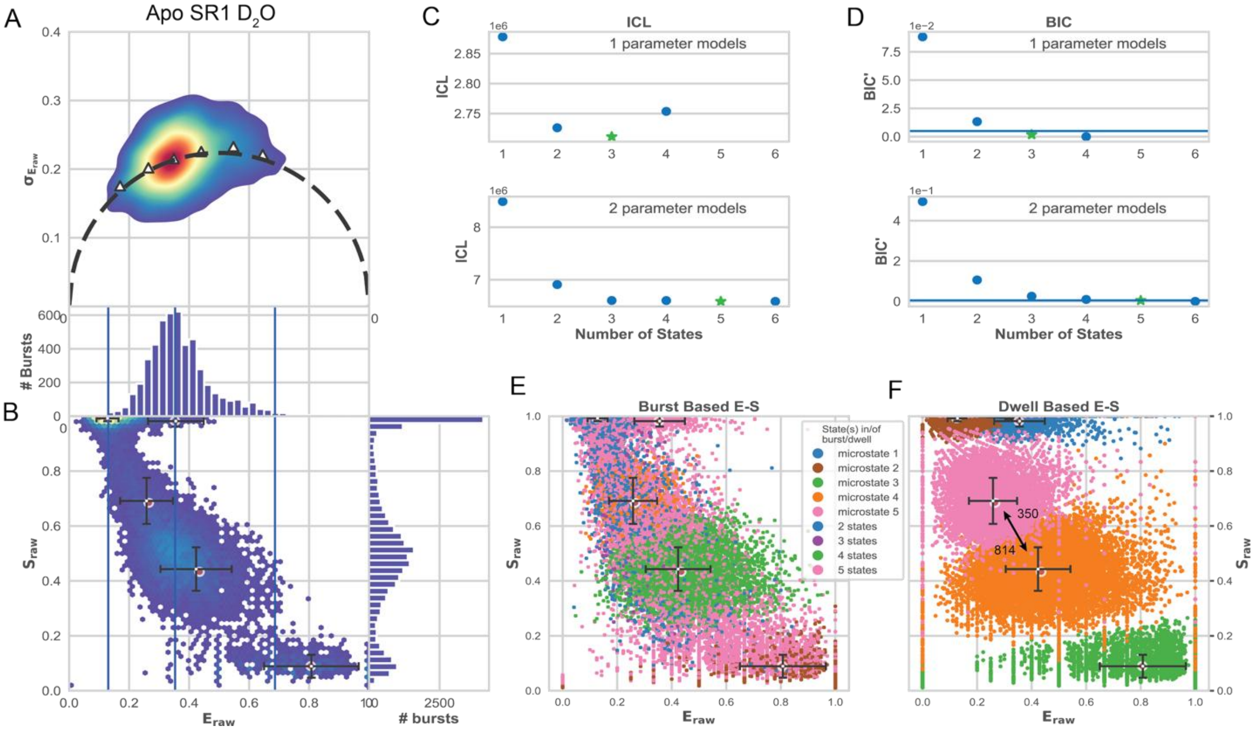


**Figure S6.** A) smFRET burst variance analysis (BVA) of bursts for apo SR1 in $D_2O$ identified by an all channel burst search. B) Stoichiometry (S) versus FRET Efficiency (E) plot of raw smFRET burst data. H2MM analysis was performed with spH2MM (C and D upper) and mpH2MM (C and D lower). Model complexity was evaluated with (C) integrated complete likelihood (ICL) and (D) Bayesian information criterion (BIC) methods. The star identifies the minimum number of states identified by each analysis. E) Burst-based and F) dwell-based plots of smFRET bursts colored by microstate identifications. The centroid is shown by red and white dots with error bars representing the standard deviation of the S and E values from the Viterbi analysis.

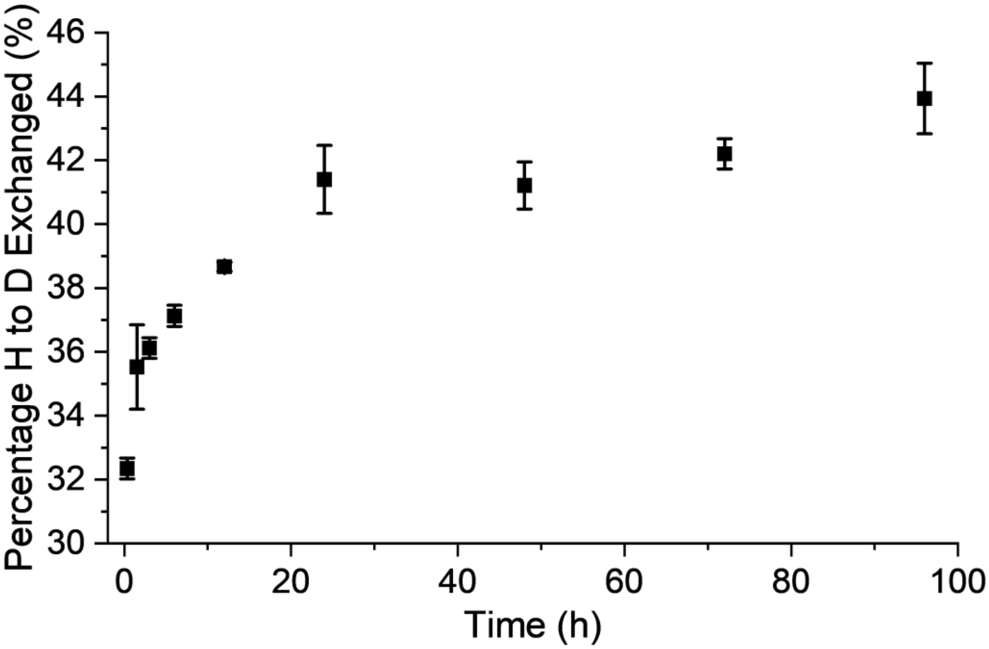


**Figure S7.** SR1 was diluted in EDDA in $D_2O$, and the percentage of exchangeable hydrogen exchanged with deuterium is plotted. All SR1-ATP experiments occurred within the time frame of 40-60 hours in $D_2O$ for this study.

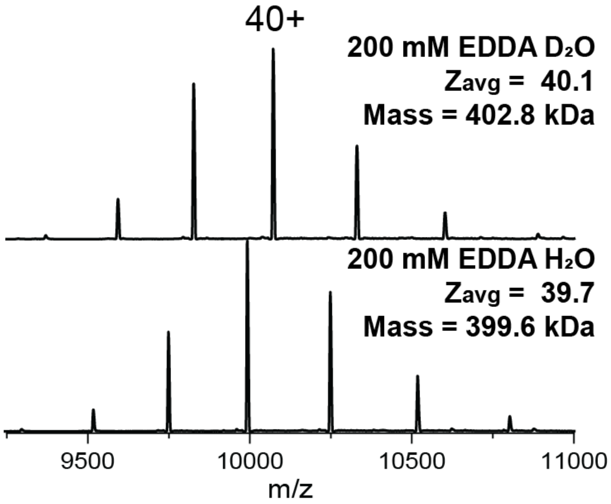


**Figure S8.** Mass spectra with mass and $Z_{avg}$ values for SR1 in $H_2O$ and $D_2O$ after being incubated at 4 °C for 48 h.

**Table S1.** Deconvoluted mass (kDa) of SR1-$ATP_n$ in $H_2O$ and $D_2O$ after 48 h of incubation at 4 °C. ΔMass represents the change in mass of each ATP addition in relation to the previous SR1$(ATP)_n$ mass. The values are the averages of triplicated data sets.

| | **$H_2O$** | | | **80% $D_2O$** | | |
| --- | --- | --- | --- | --- | --- | --- |
| | Mass (kDa) | Mass Standard Deviation (Da) | ΔMass (Da) | Mass (kDa) | Mass Standard Deviation (Da) | ΔMass (Da) |
| SR1 (apo) | 399.67 | 23 | | 402.86 | 23 | |
| SR1-$ATP_1$ | 400.19 | 17 | 524 | 403.40 | 25 | 536 |
| SR1-$ATP_2$ | 400.72 | 20 | 527 | 403.92 | 32 | 524 |
| SR1-$ATP_3$ | 401.25 | 18 | 537 | 404.46 | 27 | 536 |
| SR1-$ATP_4$ | 401.79 | 16 | 534 | 405.00 | 28 | 539 |
| SR1-$ATP_5$ | 402.32 | 15 | 529 | 405.54 | 36 | 537 |
| SR1-$ATP_6$ | 402.86 | 23 | 539 | 406.07 | 31 | 532 |
| SR1-$ATP_7$ | 403.38 | 6 | 526 | 406.59 | 32 | 526 |

**Table S2.** Full width at half maximum of each peak for the deconvoluted mass spectra of SR1-$ATP_n$ in $H_2O$ and $D_2O$ (kDa).

| | **$H_2O$** | **$D_2O$** |
| --- | --- | --- |
| SR1 (apo) | 0.15 | 0.11 |
| SR1-$ATP_1$ | 0.05 | 0.05 |
| SR1-$ATP_2$ | 0.10 | 0.23 |
| SR1-$ATP_3$ | 0.04 | 0.06 |
| SR1-$ATP_4$ | 0.23 | 0.16 |
| SR1-$ATP_5$ | 0.11 | 0.17 |
| SR1-$ATP_6$ | 0.37 | 0.50 |
| SR1-$ATP_7$ | 0.05 | 0.13 |
